# Diatom Frustules as Natural 3D Templates for Bioengineering Luminescent Porous Silicon Replicas for Medical Applications

**DOI:** 10.64898/2026.12.21.775759

**Authors:** Kshipra Naik, Somayeh Farazpour, Maria Mangini, Mariano Gioffre’, Principia Dardano, Anna Chiara De Luca, Ilaria Rea, Luca De Stefano

## Abstract

Diatom frustules possess intricate three-dimensional hierarchical architectures that provide unique natural templates for the fabrication of structurally complex nanomaterials. In this study, diatomite-derived nanoparticles were converted into porous silicon nanoparticle replicas through a modified magnesiothermic reduction process, enabling the transformation of naturally occurring biosilica into a semiconductor material while preserving its characteristic morphology. Diatomite was downsized to nanoparticles by ultrasonication and purified before reduction with magnesium at 650 °C using a rapid thermal annealing process. The modified process reduced the reaction time to 2 h and employed a quartz boat under continuous nitrogen flow instead of conventional sealed-ampoules used in tube furnaces, providing a simpler configuration with potential for scale-up. The resulting silicon nanoparticles retained a porous morphology and exhibited an average hydrodynamic diameter included between 300 and 400 nm. Complementary elemental and spectroscopic analyses, including Raman spectroscopy, confirmed the silica-to-silicon transformation. Importantly, magnesiothermic conversion introduced intrinsic red photoluminescence centered at approximately 730 nm, providing an attractive optical property for potential bioimaging applications. Under simulated physiological conditions, silicon nanoparticles exhibited substantially greater reduction in particle size over 30 days than their diatomite precursors, consistent with enhanced structural degradation. Preliminary cytocompatibility studies in non-tumorigenic human colon mucosal cells and colorectal carcinoma cells revealed no marked inhibition of cell growth at concentrations up to 100 µg/mL over 72 h, indicating that the conversion process did not substantially compromise cellular tolerance under the investigated conditions. Overall, this study demonstrates a rapid, relatively low-temperature, and potentially scalable route for producing porous, photoluminescent silicon nanoparticles from abundant and low-cost diatomite. The combination of hierarchical porosity, photoluminescence, biocompatibility, and enhanced degradability highlights the potential of these nature-derived silicon nanoparticles for emerging applications in nanomedicine, including bioimaging, drug delivery, diagnostics, and theranostics.

## INTRODUCTION

Diatoms are unicellular microalgae characterized by intricate and hierarchically porous biosilica frustules, which exhibit remarkable structural diversity spanning from micro- to nanoscale (Round et al., 1990; Lomora et al., 2019). These species-specific biosilica architectures possess highly ordered pore networks, complex morphologies, and large surface areas, providing structural features that are difficult to reproduce using conventional synthetic fabrication methods (Ragni et al., 2017). The frustules are nontoxic, inert with optically active surface geometry, thermal stability, high mechanical strength, large surface area, and tailorable surface chemistry (Gordon et al., 2009). In addition to their structural complexity, diatoms can be cultivated under controlled conditions, while fossilized diatom deposits, commonly referred to as diatomite or diatomaceous earth, are naturally abundant and commercially available at relatively low cost (Naik et al., 2026). These characteristics have established diatom-derived silica as an attractive biomaterial and have contributed to its longstanding use in food, pharmaceutical, filtration, and other industrial applications (Terracciano et al., 2018; Tramontano et al., 2020, 2021, 2023; Managò et al., 2021; Sharma et al., 2021; Delle Cave et al., 2024).

While the intrinsic properties of diatom biosilica already make frustules highly attractive for a wide range of technological and biomedical applications, their performance can be further tailored to meet the specific requirements of advanced in vivo applications. In particular, preserving their unique hierarchical micro- and nanostructure while introducing greater chemical versatility and biodegradability could facilitate surface functionalization and promote controlled degradation and clearance in biological environments. Strategies aimed at modifying or replacing the native silica composition while retaining the naturally evolved architecture of the frustule therefore represent a promising route toward next-generation diatom-derived biomaterials (Rea et al., 2016).

The scalable production of smart nanostructured materials with complex, anisotropic, and non-spherical nanoparticle architectures is challenging. Techniques such as self-assembly, photolithography, template-assisted molding, and microfluidic fabrication can generate structurally controlled nanomaterials; however, these approaches often require sophisticated instrumentation, multiple processing steps, expensive precursors, or harsh chemical conditions, which can limit their scalability and economic feasibility (Bao et al., 2007). Conventional fabrication approaches may also be energy intensive, generate low yields or undesirable by-products, and suffer from reproducibility issues associated with nanoparticle agglomeration (Lo Presti et al., 2021). Therefore, it is indispensable to develop more sustainable, eco-friendly, cost-effective, and facile routes that use renewable and easily accessible resources (Korsunsky et al., 2020). In this context, diatom frustules provide naturally evolved three-dimensional templates in which sophisticated hierarchical structures are generated biologically under mild conditions, offering an attractive alternative to fully synthetic fabrication.

Among the approaches available for converting silica into silicon, carbothermal reduction of silica to silicon requires temperatures well above the silicon melting point (≥ 2000 °C), while electrochemical reduction in molten salts can produce silicon at lower temperatures (≤ 850 °C) but does not preserve the microscale morphology of the silica template. In contrast, magnesiothermic reduction enables the conversion of three-dimensional nanostructured silica into porous nanocrystalline silicon replicas at a substantially lower temperature of 650 °C (Bao et al., 2007). Therefore, it is a particularly promising strategy for overcoming the limitations of diatom biosilica. Bao et al. demonstrated that *Aulacoseira* diatom biosilica could be transformed into silicon-based replicas through magnesiothermic reduction at 650 °C in 2.5 hours, in which magnesium acted as a reducing agent to convert silica (SiO_2_) into silicon (Si) while preserving the intricate structural features of the diatom template (Bao et al., 2007). Subsequently, the electronic and reducing properties of silicon enabled electroless deposition of metals onto the porous silicon replicas, followed by selective silicon dissolution to produce interconnected nanocrystalline silver, gold, or palladium networks while preserving the 3D morphology of the biosilica template (Bao et al., 2009). This work further demonstrated the versatility of this strategy for generating silicon replicas from biological templates for producing architecturally complex materials (Bao et al., 2009). Additionally, compared to the conventional silicon fabrication methods, template-directed magnesiothermic reduction offers the advantage of converting naturally occurring, hierarchically structured silica into silicon while retaining the three-dimensional architecture of the original template.

Processing conditions are critical during the magnesiothermic conversion, as excessive temperatures or prolonged durations may compromise the structural integrity of diatom-derived templates and promote undesirable side reactions. Maher et al. subsequently demonstrated the conversion of diatomite into porous silicon structures using magnesiothermic reduction at a moderate temperature of 650 °C for 6 hours while maintaining the characteristic hierarchical morphology of the diatom frustules (Maher et al., 2015, 2016). This work established the potential of magnesiothermic reduction as a route toward structurally preserved porous silicon derived from diatom biosilica. Nevertheless, further optimization of the processing configuration is desirable to simplify the procedure, shorten processing time, and facilitate scale-up.

Accordingly, this study has three main objectives. The first is to develop an originally modified magnesiothermic reduction process for the preparation of porous silicon nanoparticle (SiNP) replicas from low-cost natural diatomite and to characterize their structural, chemical, and optical properties relevant to nanomedicine applications. The second is to investigate the degradation behavior of the resulting diatom-derived SiNPs under physiological conditions, a critical parameter for potential in vivo applications such as drug delivery and biosensing. The third is to evaluate their preliminary cytocompatibility using healthy human colon mucosal cells (CCD 841 CoN) and human colorectal carcinoma cells (SW620), as an initial step toward assessing their suitability for future biomedical applications.

Bao et al. (2007, 2009) and Maher et al. (2015) investigated the magnesiothermic reduction of diatom biosilica to silicon using microscale particles, while Maher et al. (2016) also reported the conversion of diatomite microparticles to silicon microparticles, followed by size reduction. In the present study, natural diatomite was downsized to nanoparticles by ultrasonication prior to magnesiothermic reduction at 650 °C for 2 h using a rapid thermal annealing process, compared with the 6 h reaction time reported by Maher et al. (2016). The reaction was carried out in a quartz boat under continuous nitrogen flow, followed by HCl leaching to remove magnesium-containing reaction by-products. The overall process is illustrated in **Figure 1**.

**FIGURE 1.**
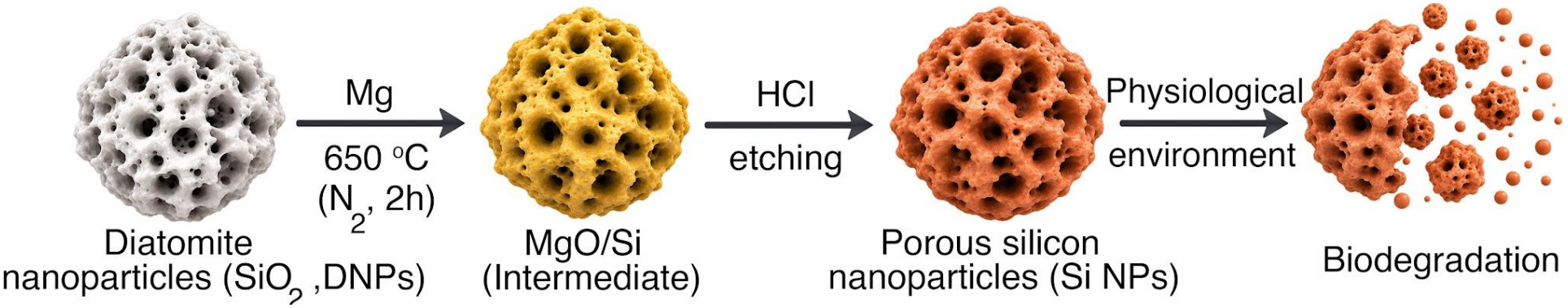
Schematic presentation of the magnesiothermic reduction process used to convert DNPs into porous SiNPs.

The silica-to-silicon transformation was investigated using complementary morphological, elemental, and spectroscopic analyses. Scanning electron microscopy (SEM) was employed to examine nanoparticle morphology and the preservation of diatom-derived structural features, while energy-dispersive spectroscopy (EDS) provided information on changes in elemental composition, particularly the relative oxygen content. Fourier-transform infrared (FTIR) spectroscopy was used to investigate the surface chemistry and evolution of Si–O–Si and Si–H bonds. Raman spectroscopy provided complementary evidence of silicon formation through the appearance of its characteristic optical phonon band near 520 cm⁻¹, which may shift and broaden in nanostructured materials (Parker et al., 1967; Campbell and Fauchet, 1986). Importantly, the distinctive Raman signature of SiNPs could also be exploited for label-free investigation of their cellular uptake and intracellular distribution, as previously explored for porous SiNPs and diatomite-derived nanocarriers (Tolstik et al., 2016; Managò et al., 2018).

Another attractive feature of nanostructured silicon is its intrinsic photoluminescence (PL), which can arise from quantum confinement and surface-related electronic states (Canham, 1990; Cullis et al., 1997). In particular, luminescent porous SiNPs emitting in the visible-to-near-infrared spectral range have attracted considerable interest in biomedical imaging applications (Park et al., 2009; Park et al., 2019). Combining the naturally evolved architecture of diatom-derived templates with the distinctive Raman and PL properties of silicon could therefore provide complementary optical approaches for future investigations of nanoparticle localization and interactions with biological systems.

Overall, this work explores a simplified strategy for obtaining optically active SiNPs from an abundant and low-cost biological silica source, providing a foundation for further investigations into their potential applications in bioimaging and nanomedicine.

## MATERIALS AND METHODS

### Chemicals and Reagents

Diatomite was obtained from DEREF Spa (Castiglione in Taverina, Viterbo, Italy). Absolute ethanol was purchased from VWR International, France. Sulfuric acid (H_2_SO_4_) was purchased from Carlo Erba, France. Hydrogen peroxide (H_2_O_2_) was purchased from ROMIL Ltd., United Kingdom. Phosphate buffered saline (PBS) tablets, magnesium (Mg) powder, and hydrochloric acid (HCl) were purchased from Sigma-Aldrich, Italy. All chemicals and reagents were used as received without further purification steps. Aqueous solutions used in this study were prepared with high purity deionized (DI) water (18.2 MΩ) obtained from MILLIQ DIRECT 8, Merck Millipore, Germany.

### Preparation of SiNP Replicas from Diatomite Nanoparticles (DNPs)

DNPs were obtained by sonication and purification of natural diatomite powder using a modified method extensively described by our group in previous works (Rea et al., 2014). Ultrasounds were applied to diatomite powder to reduce its average size to a nanometric scale, and a uniform distribution was obtained by repeating cycles of settling and recovery. As natural diatomite needs purification treatments to remove organic and inorganic contaminants (Goren et al., 2002; Şan et al., 2009; Rea et al., 2014), the DNPs were purified by a treatment with acids to remove organic and inorganic contaminations. Precisely, to produce DNPs, 5 g of diatomite powder was dispersed in 50 ml of absolute ethanol and ultrasonicated with a Tip-Sonicator (BANDELIN electronic GmbH & Co. KG, Germany) for 60 hours at 40 % amplitude. The obtained DNPs were purified using a piranha solution prepared by mixing 30 % H_2_O_2_ and concentrated H_2_SO_4_ in a 1:4 (v/v) ratio, and HCl to remove organic and metal contaminants, respectively. For this purpose, diatomite dispersion was centrifuged and the pellet was suspended in piranha solution for 3 hours. Diatomite dispersion was then centrifuged for 15 min at 5000 rpm to remove the supernatant and was washed three times with deionized water. Subsequently, 5 M HCl solution was added to DNPs and incubated overnight at 80 °C. After HCl incubation, diatomite dispersion was centrifuged for 15 min at 5000 rpm and supernatant was removed. The pellet was washed three times with deionized water that removed excess HCl.

A simplified magnesiothermic reduction process, modified with respect to that firstly demonstrated by Sandhage group (Bao et al., 2007), was used to convert SiO_2_ of DNPs into SiNP replicas. During this process, Mg source was melted and its vapors initiated the redox reaction causing the reduction of diatomite biosilica to silicon replicas. This resulted in the production of an intermediate product MgO/Si composite containing magnesia or magnesium oxide (MgO), a by-product that was selectively removed by chemical etching using 1M HCl. Precisely, the Mg powder and the DNPs were arranged in a layer bed formation in a quartz boat; Mg at the bottom and DNPs on top. The quartz boat was then placed in a rapid thermal processing/annealing system (RTP 600, Modular Process Technology Corp., USA) under a nitrogen flow of 15 standard L min⁻¹. The temperature was initially increased from 50 to 500 °C at a rate of 15 °C s⁻¹, and subsequently increased to 650 °C at 2.5 °C s⁻¹. The sample was maintained at 650 °C for 2 h under the same nitrogen flow.

The DNPs and Mg were used without any other reducing agent in the ratio of 1:1.25 (w:w) for complete shape-preserving conversion. Subsequently, the samples were left to cool down to room temperature under constant flow of nitrogen gas. The reaction product was incubated in 1 M HCl for 3 hours under continuous stirring at 500 rpm to dissolve the by-product MgO. After which it was centrifuged at 13,000 rpm for 10 min and washed three times with water followed by three times with absolute ethanol. The obtained SiNPs (dark brown in color) were resuspended in absolute ethanol during storage until further use to prevent them from oxidation.

### Characterization

The DNPs and SINP replicas were characterized in terms of their structural, chemical, and optical properties relevant to biomedical applications. They were characterized using various analytical techniques including dynamic light scattering (DLS), SEM, EDS, FTIR, photoluminescence (PL), and Raman spectroscopy.

#### DLS

Hydrodynamic diameter and surface *ζ*-potential of DNPs (50 μg) and SiNPs (50 μg) were measured in water using a Zetasizer Nano-ZS instrument (Malvern Instrument Ltd, UK) equipped with a He-Ne laser (633 nm, scattering angle of 90°, 25 °C).

#### SEM and EDS

Nanoparticle samples dispersed in ethanol were deposited on gold coated crystalline silicon substrates mounted on a double-faced conductive adhesive tape. The morphological characterization of the samples was carried out using a Field Emission Scanning Electron Microscope, specifically the Carl Zeiss Gemini 460, which offers high-resolution imaging capabilities thanks to its field emission gun and advanced electron optics. Imaging was performed using an accelerating voltage of 10 kV and a beam current of 200 pA, parameters chosen to optimize surface resolution while limiting beam-induced damage or charging artifacts. InLens and Secondary Electron imaging detectors were employed, which enabled detailed visualization of nanoscale features and surface texture. Energy Dispersive Spectroscopy analysis was performed by Ultim Max Infinity detector equipped with Aztec home software by Oxford instruments. Elemental and chemical analysis were performed inside the SEM with an accelerating voltage of 10 kV and a beam current of 200 pA.

#### Raman Spectroscopy

For Raman spectroscopic analysis, a 3 µL aliquot of each nanoparticle suspension was deposited onto a calcium fluoride (CaF₂) slide and allowed to air-dry at room temperature. Raman spectra were acquired using a WITec Alpha300 Ri confocal Raman microscope (WITec GmbH, Ulm, Germany) equipped with a frequency-doubled Nd:YAG laser operating at 532 nm. The excitation beam was focused onto the sample using a 100X objective with a numerical aperture (NA) of 0.9 (Nikon, Japan). Raman-scattered light was collected through the same objective and dispersed using a UHTS 300 spectrometer equipped with a 600 lines mm⁻¹ grating, with detection performed using a CCD camera (Andor, USA). The integration time was set to 30 s for the DNPs and 0.5 s for the SiNPs. The laser power was set to 50 mW and 0.5 mW for the DNPs and SiNPs, respectively. For Raman imaging of the SiNPs, an 18 × 22 µm² area was mapped with a spatial step size of 0.3 µm, using a pixel integration time of 0.5 s and a laser power of 0.5 mW.

#### FTIR

Surface chemical composition of DNPs and SiNPs was investigated by FTIR. The FTIR spectra were recorded by a Nicolet iN10 MX (Thermo Scientific) equipped with a microscope, in the range 2500–675 cm^−1^ at a resolution of 4 cm^−1^. The analysis was performed with dried samples (10–15 μg) at room temperature. These measurements were performed in reflection mode on an area of 100 × 100 μm^2^. The number of scans was set to 256.

#### Steady-state PL

To investigate changes in the light emitting properties of DNPS before and after magnesiothermic conversion to SiNPs, 10 μL of nanoparticles in absolute ethanol (1 mg/ml) were deposited on a crystalline substrate and dried at room temperature. Steady-state PL spectra were excited by a continuous wave He–Cd laser at 325 nm (KIMMON Laser System). PL was collected at normal incidence to the surface of samples through a fiber, dispersed in a spectrometer (Princeton Instruments, SpectraPro 300i), and detected using a Peltier cooled charge coupled device (CCD) camera (PIXIS 100F). A long pass filter with a nominal cut-on wavelength of 350 nm was used to remove the laser line at monochromator inlet.

### In Vitro Degradation of DNPs and SiNP Replicas

The in vitro degradation behaviour of the SiNP replicas was investigated under simulated physiological conditions (PBS, pH 7.4, at 37 °C) at different time points using dynamic light scattering (DLS) and scanning electron microscopy (SEM). This set of experiments aimed to determine how the reduction process could affect the degradation behavior of DNPs and SiNPs. Samples (0.5 mg) of DNPs and their SiNP replicas were dispersed in Eppendorf tubes containing 1 mL of PBS. These tubes were placed in a shaker incubator at 150 rpm and 37 °C for 30 days. Note that these conditions, which simulated real body conditions in terms of temperature and dynamicity, were chosen to gain a more realistic insight into the degradation kinetics of these nanoparticles as a function of their chemical composition. At predetermined time intervals of 0, 15, and 30 days, 50 µL of the samples was drawn for analysis and replaced with fresh PBS to maintain perfect sink conditions throughout (Gibaldi and Feldman, 1967).

### Cell Lines and Culture Conditions

CCD 841 CoN (ATCC CRL-1790) and SW620 (ATCC CCL-227) cells were obtained from ATCC (American Type Culture Collection, Rockville, Maryland). CCD 841 CoN cells were grown in EMEM supplemented with 10 % Fetal Bovine Serum (FBS), 2 mM L-glutamine and penicillin/streptomycin (50 units mL^−1^). SW620 cells were maintained in DMEM supplemented with 10 % FBS, 2 mM L-glutamine and penicillin/streptomycin (50 units mL^−1^). Both cell lines were grown at 37 °C in a humidified atmosphere with 5 % CO_2_.

### Cytocompatibility Studies

CCD 841 CoN and SW620 cells were seeded at a density of 10,000 and 5,000 cells/well, respectively, in triplicate in a 96-well plate in 200 µL of growth medium. After 24 h, the culture medium was replaced with a medium (without FBS) containing increasing concentrations (from 0 up to 100 µg/mL) of DNPs and SiNPs. The plates were then incubated at 37 °C in an Incucyte system for real-time cell growth monitoring, evaluating cell viability and proliferation every 6 hours over a 72 hour period. Data were analyzed using the Incucyte software. Cell proliferation rates were calculated by comparing treated cells with control cells (without nanoparticle treatment). Results for continuous variables are presented as mean ± standard deviation (SD) of at least three independent experiments.

## RESULTS AND DISCUSSION

### Preparation and Characterization of SiNP Replicas from DNPs

Natural diatomite was processed by prolonged ultrasonication followed by purification treatments to obtain DNPs (Rea et al., 2014). The ultrasonication procedure reduced the size of the starting material while preserving the characteristic structural features inherited from the original diatom biosilica. The resulting DNPs served as the precursor material for all subsequent conversion experiments. To establish the physicochemical properties of the starting material, DNPs were first characterized in terms of particle size, surface charge, and morphology. Hydrodynamic diameter and surface charge of DNPs dispersed in DI water were investigated by DLS analysis. The DNPs produced by ultrasonication and purification approaches had an average size of 320 ± 30 nm and a surface charge of −32.4 ± 1.0 mV due to the negatively charged hydroxyl groups (–OH) **(Figures 2A,B).** Representative SEM images revealed the presence of irregularly shaped porous nanoparticles originating from fragmented diatom frustules, confirming that the downsizing procedure generated nanoscale biosilica particles while retaining characteristic morphological features of the parent material (**Figure 2E**). Overall, the size, surface charge, and morphology of the obtained DNPs were comparable to those previously reported for diatomite-derived nanoparticles, which had already demonstrated good biocompatibility and no significant cytotoxicity in cellular models (Rea et al., 2014; Terracciano et al., 2015, 2018; Tramontano et al., 2023).

**FIGURE 2.**
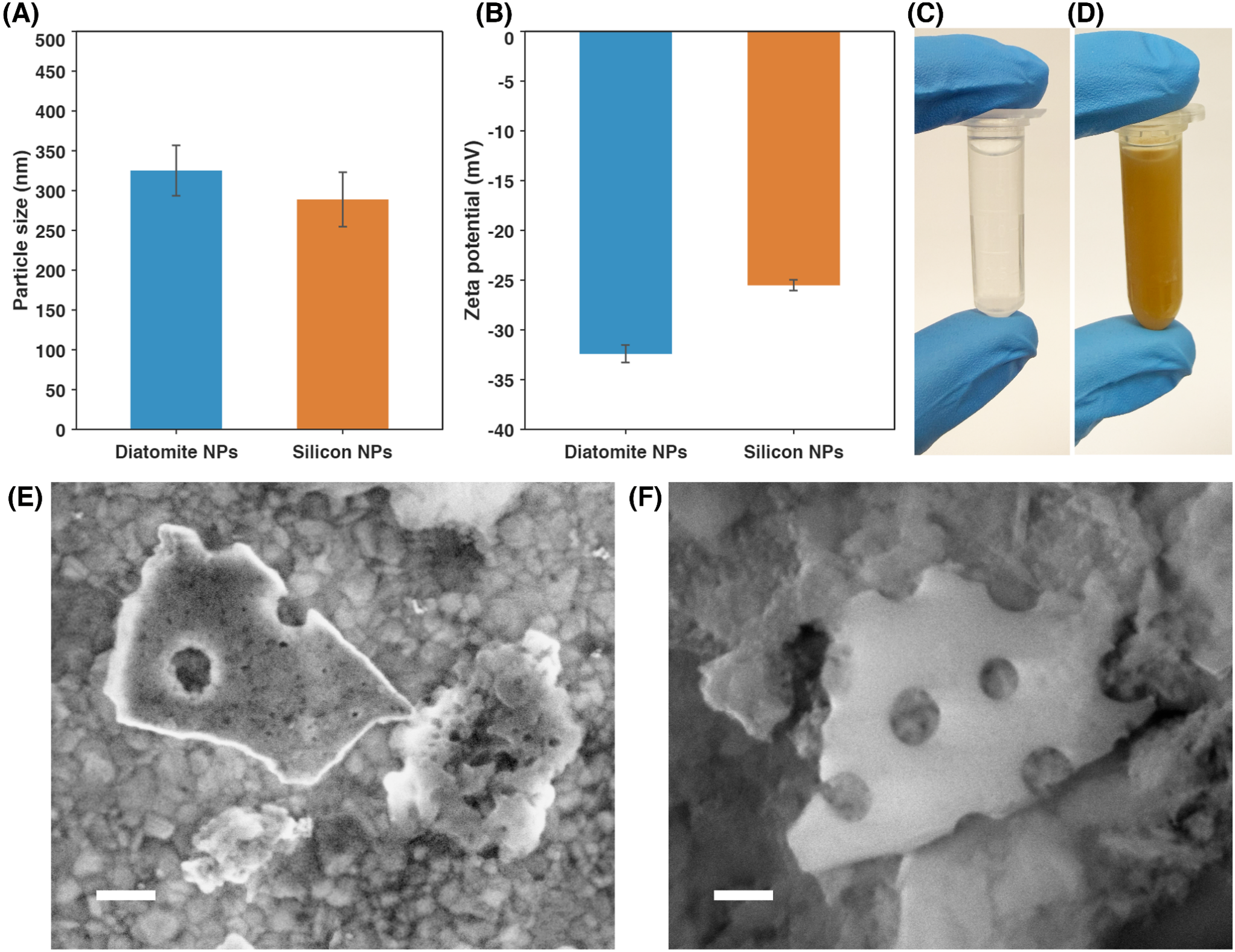
Physicochemical and morphological characterization of DNPs before and SiNP replicas after magnesiothermic reduction. **(A)** Hydrodynamic particle size and **(B)** ζ-potential of DNPs and SiNPs measured by DLS in aqueous dispersion. Data are presented as mean ± standard deviation (SD; n ≥ 3). Representative photographs of the purified DNPs suspension **(C)** and the SiNPs suspension obtained after magnesiothermic reduction and HCl purification **(D)**, illustrating the characteristic change in macroscopic appearance accompanying the silica-to-silicon conversion. Representative SEM micrographs of DNPs **(E)** and SiNPs **(F)**, showing the characteristic porous morphology of the diatom-derived structures and its preservation following magnesiothermic conversion. Scale bar: 100 nm.

DNPs were successfully converted into SiNP replicas using a modified magnesiothermic reduction process, schematically illustrated in **Figure 1**. The conversion procedure was adapted from the approach reported by Bao et al. (Bao et al., 2007, 2009) and subsequently applied to diatomite by Maher et al. (Maher et al., 2015, 2016), with modifications aimed at simplifying the experimental configuration and shortening the conversion process. In our approach, nanoparticulate diatomite was reacted with Mg in a quartz boat under continuous nitrogen flow at 650 °C for 2 h, avoiding the sealed stainless-steel ampoules and heat scavengers employed in previous configurations. Thus, in addition to being directly applicable to nanosized diatomite, the modified protocol reduced the reaction time compared with the 6 h treatment previously reported for the magnesiothermic conversion of diatomite by Maher et al. (Maher et al., 2015, 2016).

As schematically illustrated in **Figure 1**, Mg acts as the reducing agent, promoting the conversion of SiO₂ into silicon and generating Mg-containing reaction by-products that were subsequently removed by HCl etching. The hydrodynamic size and surface charge of the SiNP replicas were then evaluated and directly compared with those of the starting DNPs. Following magnesiothermic conversion, the SiNPs exhibited an average hydrodynamic diameter of 290 ± 30 nm (**Figure 2A**), comparable with that measured for the original DNPs. The absence of a substantial increase in particle size indicates that the conversion process did not induce pronounced aggregation and that the nanoparticulate dimensions of the starting material were largely retained. A similar behavior was observed for the surface charge of SiNP replicas that remained negatively charged but showed a moderate shift towards a less negative value of −25.5 ± 0.6 mV **(Figure 2B).** The negative surface charge of the SiNPs is consistent with the presence of ionizable surface groups, including silanol groups formed through surface oxidation upon exposure to the aqueous medium. Overall, the comparable hydrodynamic size and ζ-potential values indicate that magnesiothermic conversion did not markedly alter the particle dimensions or surface charge, preserving physicochemical characteristics relevant to subsequent biological investigations. Moreover, the presence of reactive surface groups may provide useful sites for further surface functionalization and conjugation with biomolecules, expanding the potential of these nanoparticles for biomedical applications.

A marked change in the macroscopic appearance of the nanoparticle suspensions was also observed following conversion. The purified DNPs suspension exhibited the characteristic pale/whitish appearance of the biosilica precursor **(Figure 2C)**, whereas the SiNPs suspension displayed a distinct dark brown coloration after magnesiothermic reduction and HCl purification **(Figure 2D)**, providing an initial qualitative indication of the material transformation. The morphological preservation and effective silica-to-silicon conversion were subsequently investigated by complementary microscopic, elemental, and spectroscopic analyses.

SEM analysis of the SiNPs showed that the overall morphology of the starting DNPs was largely preserved after magnesiothermic reduction (**Figures 2E,F**). The SiNP replicas retained the irregular shape and porous surface features characteristic of the original diatomite-derived nanoparticles, with no evident increase in particle aggregation. Their dimensions remained in the same nanometric range as those of the starting DNPs. These observations indicate that the modified magnesiothermic conversion preserved the main morphological features of the diatomite-derived nanostructures while converting their chemical composition.

EDS analysis provided further evidence of the compositional changes induced by the reduction process. The starting DNPs displayed the expected Si and O signals associated with their silica-based composition (**Figure 3A**), whereas the oxygen signal was markedly reduced after magnesiothermic conversion (**Figure 3B**), consistent with the reduction of SiO₂ to Si. Moreover, no detectable Mg signal was observed in the SiNP replicas after HCl treatment, indicating the effective removal of residual Mg-containing reaction products during the post-reduction purification step.

**FIGURE 3.**
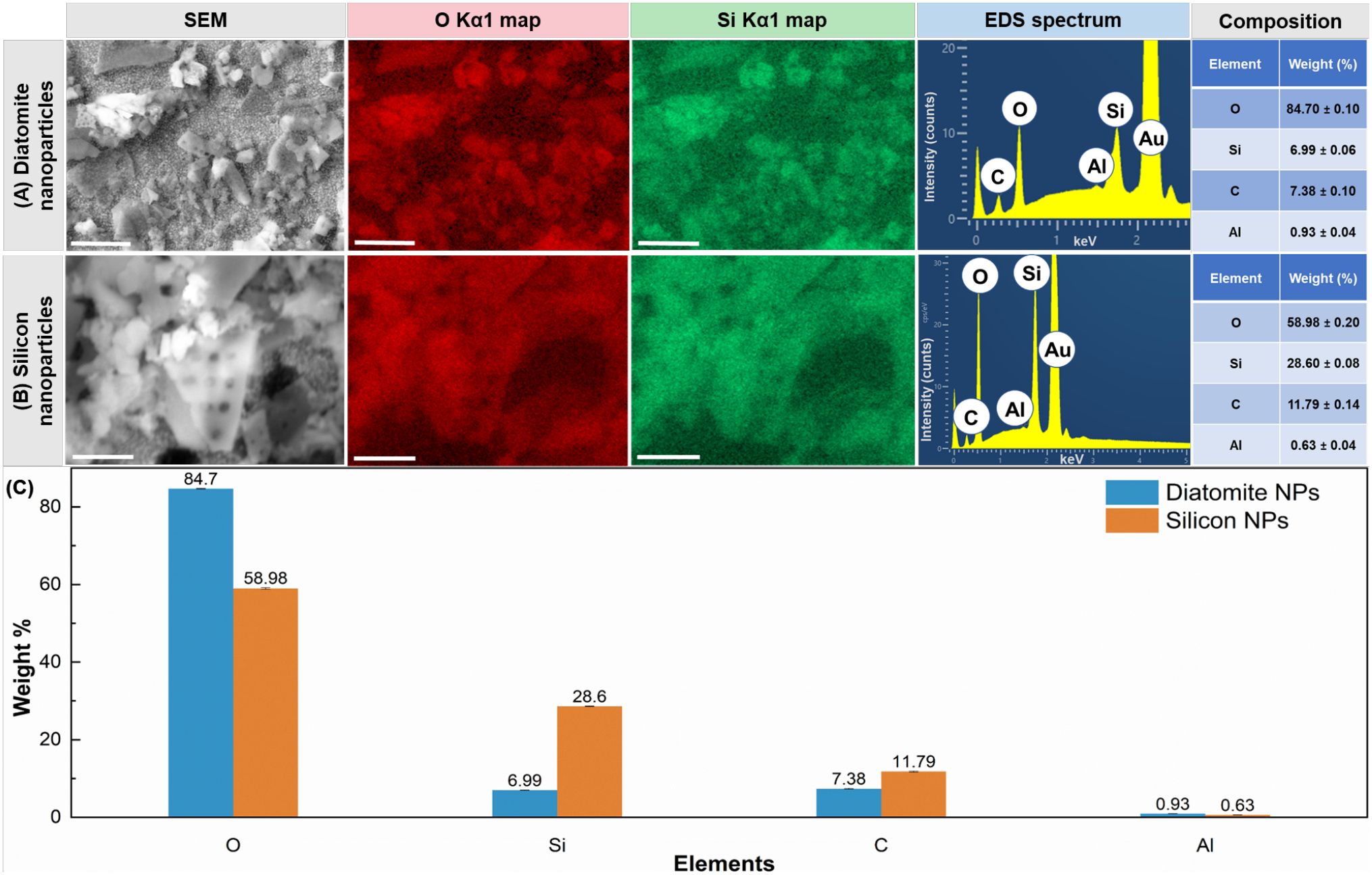
Morphological and elemental characterization of DNPs before and SiNPs after magnesiothermic reduction. SEM micrographs, EDS elemental maps (O Kα1 and Si Kα1), EDS spectra and quantitative elemental composition of **(A)** DNPs, Scale bar: 500 nm and **(B)** silicon nanoparticle replicas (Si NPs), Scale bar: 250 nm. **(C)** Comparison of the elemental composition (weight %) obtained by EDS analysis. Error bars represent the standard deviation from replicate measurements (n ≥ 3).

To further investigate the structural transformation induced by magnesiothermic reduction, the starting DNPs and the resulting SiNP replicas were characterized by Raman spectroscopy (**Figure 4**). The mean Raman spectrum of the DNPs (**Figure 4A**) exhibited the characteristic vibrational response of a predominantly amorphous silica network. A broad contribution extending approximately from 370 to 500 cm⁻¹ was observed, corresponding to deformation modes associated with the disordered Si–O–Si network (Managò et al., 2018). Raman bands in this low-wavenumber region, including contributions around 440–500 cm⁻¹, are characteristic of structurally disordered silica and have also been reported for diatomaceous silica (Yuan et al., 2004; Alessi et al., 2014).

**FIGURE 4.**
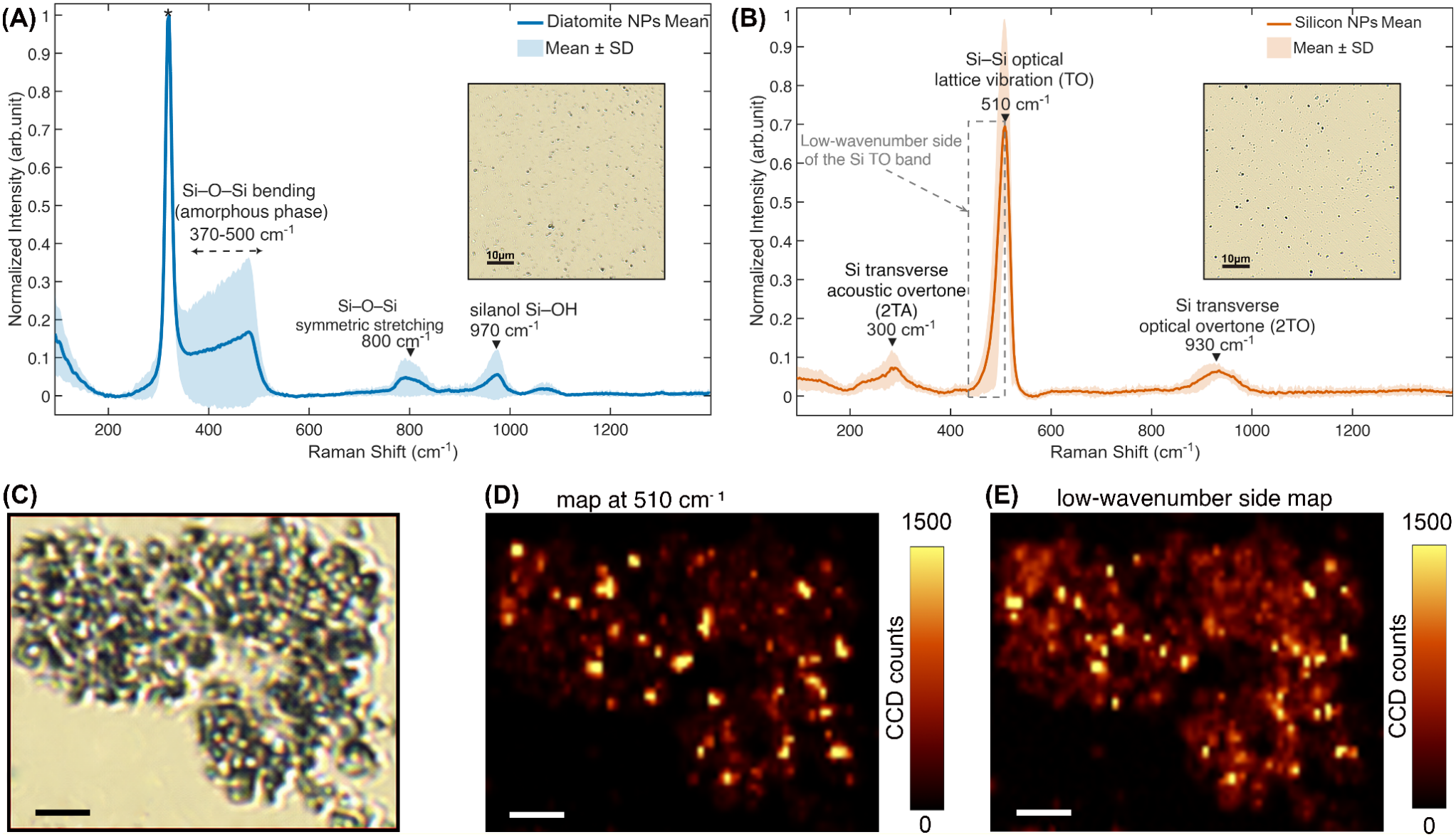
Raman spectroscopic characterization and spatial Raman imaging of DNPs and SiNP replicas following magnesiothermic reduction. **(A)** Mean Raman spectrum of DNPs, with the shaded region representing the standard deviation (SD), showing characteristic vibrational features of the amorphous silica network. **(B)** Mean Raman spectrum of the SINPs. The red dashed region highlights the low-wavenumber side of the main Si phonon band investigated by Raman imaging. **(C)** Bright-field image of a region of interest of the SiNP sample. **(D)** Raman intensity map obtained around the maximum of the Si optical phonon band (∼510 cm⁻¹), highlighting regions exhibiting the strongest Raman response at the dominant Si peak position. **(E)** Raman intensity map obtained from the low-wavenumber side of the Si phonon band, revealing additional regions of the nanoparticle morphology contributing at lower Raman shifts. Insets in **(A)** and **(B)** show representative bright-field images of the sample fields used for point spectral acquisition. Scale bars are 10 µm in the insets of **(A)** and **(B)**, and 3 µm in panels **(C–E)**.

Additional bands were observed around 800 and 970 cm⁻¹. The former was attributed to a Si–O–Si-related vibration, consistent with bands reported at approximately 794–800 cm⁻¹ for diatomaceous silica (Yuan et al., 2004), whereas the latter was assigned to silanol-related (Si–OH) vibrations, in agreement with a Raman feature reported at approximately 973 cm⁻¹ for diatom-derived biosilica (Nowak et al., 2020). Overall, these spectral features are consistent with the predominantly amorphous silica structure of the DNPs. The intense sharp band at approximately 321 cm⁻¹, marked with an asterisk in **Figure 4A**, originates from the CaF₂ substrate. Following magnesiothermic reduction, the Raman profile changed markedly, with strong suppression of the broad silica-related features and the emergence of the characteristic phonon modes of elemental silicon (**Figure 4B**). The SiNP replicas displayed an intense first-order optical phonon band centered at approximately 510 cm⁻¹, compared with the ∼520 cm⁻¹ position characteristic of bulk crystalline silicon (Parker et al., 1967). The downshift and broadening of the Si phonon band are consistent with nanostructured silicon and may result from phonon confinement, structural disorder, and local strain (Campbell and Fauchet, 1986; Papadimitriou et al., 1999). Weaker Raman features were also observed at approximately 300 and 930 cm⁻¹, consistent with second-order Si phonon scattering. Second-order Raman contributions in nanocrystalline silicon are particularly sensitive to structural confinement and disorder (Mishra and Jain, 2001). Importantly, a closely related study based on magnesiothermic reduction of diatomaceous earth and other biogenic silica reported silicon Raman bands at approximately 519 and 925 cm⁻¹ in nanoporous silicon, corresponding closely to the first- and second-order features observed in the present samples (Aggrey et al., 2020; Seroka et al., 2023). The mean spectrum of the SiNP replicas also exhibited substantial variability on the low-wavenumber side of the main Si phonon band, as evidenced by the asymmetric standard deviation envelope highlighted in **Figure 4B**. To investigate the spatial origin of this spectral variability, Raman imaging was performed over the region indicated in the bright-field image in **Figure 4C**. The Raman intensity map acquired around the maximum of the Si phonon band (∼510 cm⁻¹) revealed localized regions with a strong Raman response (**Figure 4D**), whereas mapping the low-wavenumber side of the band revealed signal over a broader portion of the nanoparticle structures (**Figure 4E**).

These different spatial distributions demonstrate heterogeneity in the local Si Raman response and are consistent with spatial variations in the position and/or line shape of the Si phonon band. Such variations may arise from local differences in nanocrystalline domain size, structural disorder, and strain, all of which can influence the first-order Raman response of nanostructured silicon (Campbell and Fauchet, 1986; Papadimitriou et al., 1999). Overall, the transition from the vibrational fingerprint of amorphous silica in the DNP precursor to the characteristic first- and second-order phonon response of silicon provides strong spectroscopic evidence for the successful conversion of diatomite-derived silica into nanostructured silicon. Raman imaging further reveals spatial heterogeneity in the silicon phonon response within the converted nanoparticle structures.

FTIR spectroscopy provided complementary information on the chemical transformation and surface composition of the nanoparticles (**Figure 5A**). The spectrum of the starting DNPs was dominated by the characteristic Si–O–Si asymmetric stretching band centered at approximately 1080–1100 cm⁻¹, consistent with the silica framework of diatomite (Rea et al., 2014). After magnesiothermic reduction, this band was markedly modified but remained detectable, consistent with residual silica and/or Si–O–Si linkages formed through subsequent oxidation of the silicon replicas. Such an interpretation is supported by previous FTIR studies demonstrating the formation of oxygen-containing surface species during porous silicon oxidation, including increased Si–O–Si absorption upon exposure to ambient air (Mawhinney et al., 1997; Arad-Vosk and Sa’ar, 2014). At the same time, new vibrational features appeared at approximately 2250 cm⁻¹ and 880–900 cm⁻¹, attributable to Si–H stretching and bending modes, respectively (Maher et al., 2015). The emergence of Si–H-related surface functionalities, together with the substantial modification of the silica-related FTIR bands, is consistent with the formation of a silicon-rich material bearing hydrogen-terminated and partially oxidized surface species.

**FIGURE 5.**
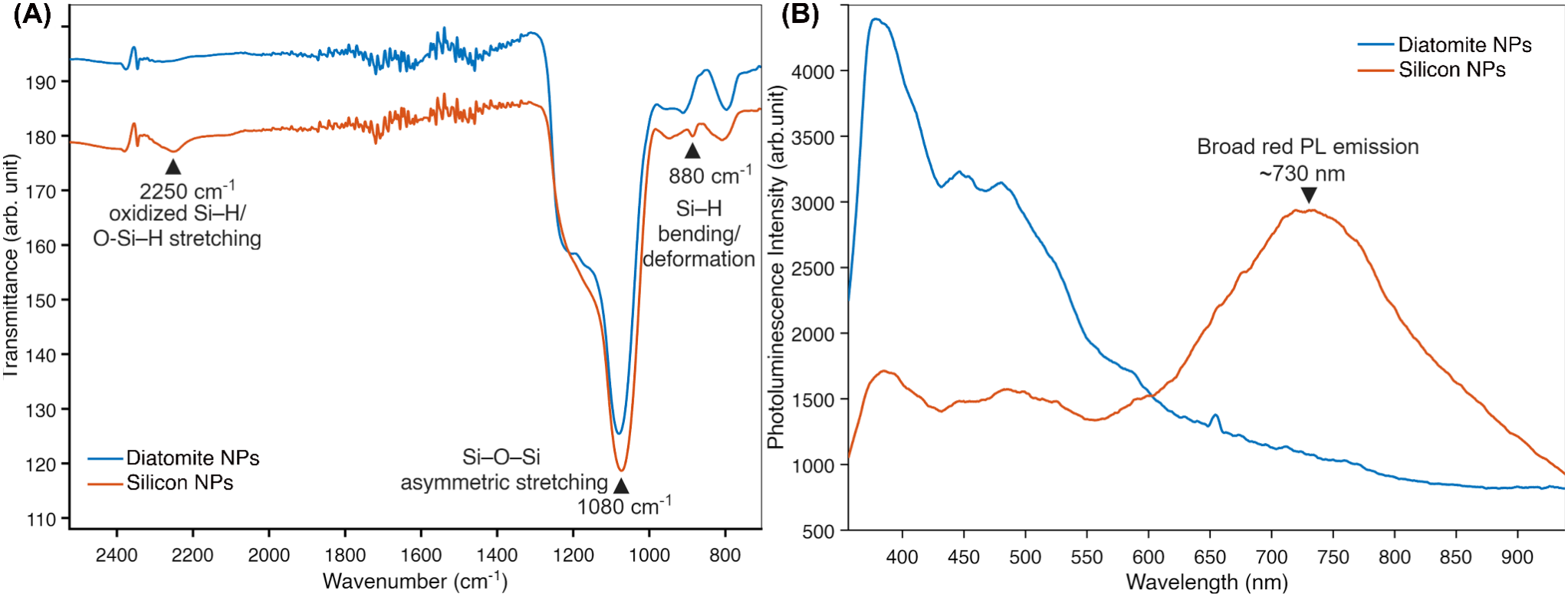
FTIR and PL characterization of DNPs and SiNPs following magnesiothermic reduction. **(A)** FTIR spectra of DNPs and SiNPs. Both spectra exhibit a Si–O–Si asymmetric stretching contribution around 1080 cm⁻¹, while the SiNPs additionally show Si–H-related vibrational features at approximately 2250 cm⁻¹ and 880 cm⁻¹, assigned to oxidized Si–H/O–Si–H stretching and Si–H bending/deformation modes, respectively. **(B)** PL spectra of DNPs and SiNPs under 325 nm excitation.

PL measurements revealed a marked change in the optical response following the conversion of diatomite-derived silica into SiNPs (**Figure 5B**). Under 325 nm excitation, the starting DNPs exhibited emission predominantly in the blue region, which has previously been associated with defect-related states in diatom biosilica, including oxygen vacancies and surface hydroxyl groups (Setaro et al., 2007; Rea et al., 2014). In contrast, the SiNP replicas displayed a broad and intense emission band extending across the red/near-infrared region, with a maximum at approximately 730 nm, which was absent in the starting DNPs.

The emergence of this broad red emission represents a substantial modification of the PL properties following magnesiothermic conversion and is consistent with the characteristic luminescent behavior reported for nanostructured porous silicon. Such emission has been associated with contributions from quantum-confined silicon domains and surface/interface-related electronic states, although the relative contribution of these mechanisms depends strongly on nanostructure and surface chemistry (Canham, 1990; Cullis et al., 1997; Melnikov and Chelikowsky, 2004; Wang et al., 2005; Priolo et al., 2014). Together with the compositional and spectroscopic analyses, the PL results therefore provide additional evidence of the profound physicochemical transformation induced by the silica-to-silicon conversion. Moreover, the red-shifted emission of the resulting SiNPs represents an attractive optical property for their potential use in bioimaging and theranostic applications.

Overall, the complementary physicochemical, morphological, and spectroscopic analyses demonstrate the successful conversion of diatomite-derived silica nanoparticles into SiNP replicas by the modified magnesiothermic reduction process. Building on the approaches previously reported (Bao et al., 2007, 2009; Maher et al., 2015, 2016), the process was adapted to nanoparticulate diatomite and simplified through the use of rapid thermal annealing at 650 °C for 2 h under continuous nitrogen flow, substantially shortening the reaction time compared with the 6 h treatment previously reported for diatomite conversion. Importantly, this modification enabled the silica-to-silicon transformation while largely preserving the nanoparticle dimensions and characteristic porous morphology of the starting DNPs. At the same time, the conversion produced marked changes in elemental composition, surface chemistry, and optical properties, including the emergence of red/near-infrared PL. Taken together, these results establish a simplified and time-efficient route for producing porous, optically active SiNPs from low-cost natural diatomite, providing a promising platform for further functionalization and biomedical investigation.

### In Vitro Degradation of DNPs and SiNP Replicas

Nanomaterials proposed for in vivo nanomedicine applications should also degrade into nontoxic species that can be incorporated into the living environment without safety issues. Poor degradability is reported as one of the major problems for diatom silica micro/nanocarriers for drug delivery and biosensing applications as indicated in previous studies (Kumeria et al., 2013; Chandrasekaran et al., 2014; Maher et al., 2015, 2016). To confirm degradation properties of the prepared SiNP replicas, their in vitro degradation behavior was evaluated under simulated physiological conditions (PBS at pH 7.4 and 37 °C) in comparison to DNPs. The in vitro degradation behavior of DNPs and SiNPs was monitored over 30 days by DLS, with changes in hydrodynamic diameter and surface charge used as indicators of changes in particle integrity and surface characteristics (**Figure 6A**). At day 0, the DNPs and SiNPs exhibited comparable hydrodynamic diameters of approximately 430 ± 60 and 420 ± 60 nm, respectively, indicating similar initial size distributions. Over the incubation period, however, the two materials exhibited markedly different size evolution. The mean size of the DNPs decreased to approximately 402 ± 12 nm after 15 days and remained relatively stable at 289 ± 14 nm after 30 days, corresponding to an overall reduction of approximately 33 %. In contrast, the SiNPs exhibited a substantially greater decrease in hydrodynamic diameter, from approximately 420 nm initially to 256 ± 17 nm after 15 days and 162 ± 13 nm after 30 days, corresponding to an overall reduction of approximately 62 %. The results suggested a considerably faster structural degradation of the SiNPs in comparison to DNPs under the investigated conditions.

**FIGURE 6.**
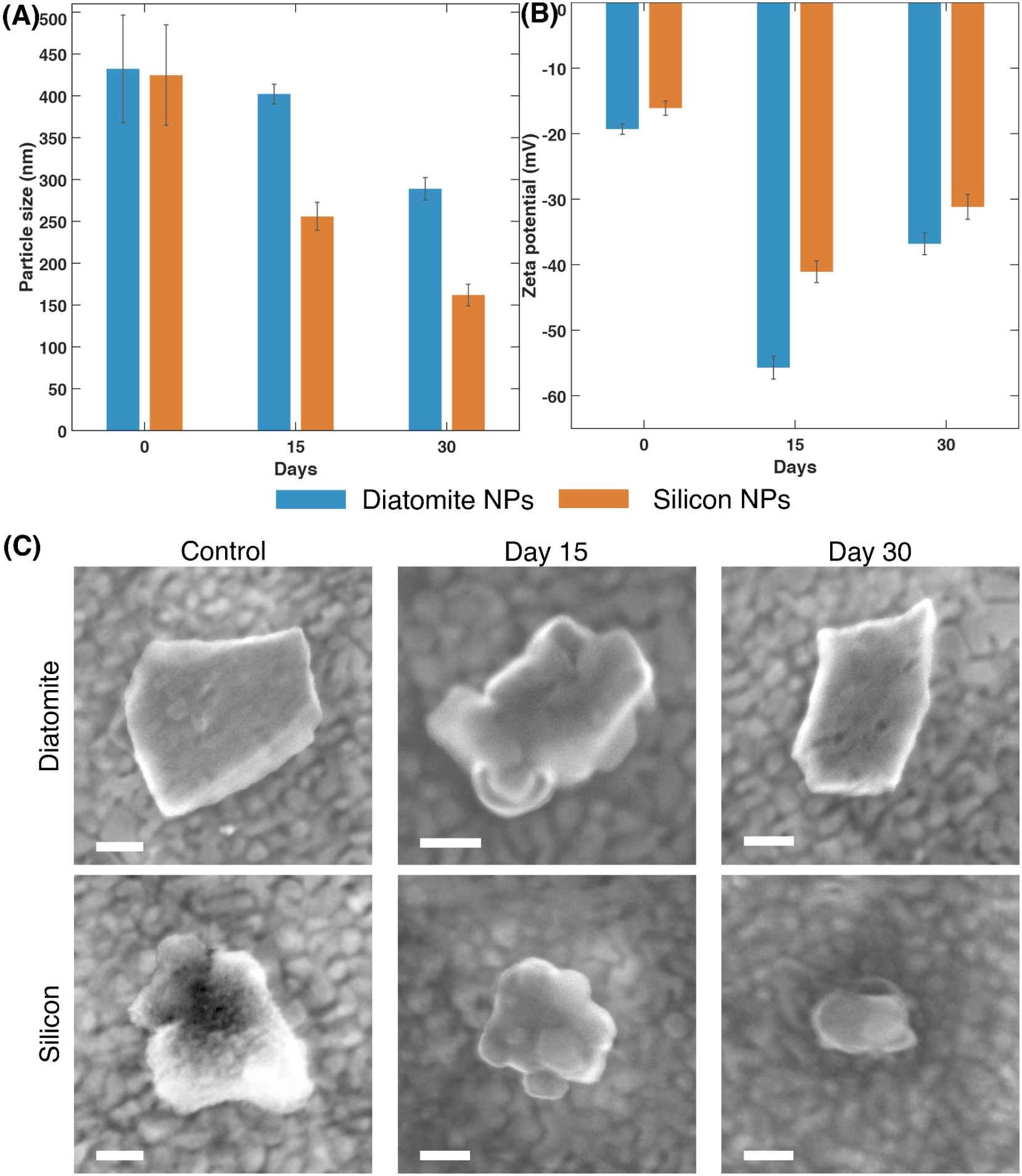
In vitro degradation behavior of DNPs and SiNPs under simulated physiological conditions. **(A)** Evolution of hydrodynamic diameter measured by DLS after incubation in PBS (pH 7.4) at 37 °C for 0, 15, and 30 days. **(B)** Corresponding changes in ζ-potential over the same incubation period. Data are presented as mean ± standard deviation (SD; n ≥ 3). **(C)** Representative SEM micrographs showing the morphological evolution of DNPs (upper row) and SiNPs (lower row) at day 0 (control), day 15, and day 30. The SiNPs exhibit a more pronounced progressive reduction in particle dimensions over the incubation period, in agreement with the DLS measurements. Scale bar: 100 nm.

The zeta-potential measurements (**Figure 6B**) provide additional information on the evolution of the particle surface during degradation. Initially, both DNPs and SiNPs exhibited moderately negative zeta potentials, approximately −19.3 ± 0.8 mV and −16.1 ± 1.1 mV, respectively. After 15 days, the zeta potential of both materials became substantially more negative, reaching approximately −55.7 ± 1.8 mV for the DNPs and −41.1 ± 1.6 mV for the SiNPs. At day 30, the values shifted back towards less negative potentials, reaching −36.8 ± 1.7 mV and −31.2 ± 1.9 mV for the DNPs and SiNPs, respectively. The similar evolution of surface charge for the two materials suggests that changes in surface chemistry occurred during incubation and that these changes were not solely responsible for the substantially different size-reduction profiles. The pronounced increase in negative surface charge at day 15 may be attributed to hydrolysis of Si-O-Si bonds to produce increasing Si-OH (silanol) groups on nanoparticle surfaces that readily deprotonate to form negatively charged Si-O^-^ at pH 7.4. Additionally, high concentration of phosphate ions in PBS can selectively adsorb on the hydrated surface of degrading nanoparticles further enhancing their net negative surface charge. The subsequent shift toward less negative values at day 30 may indicate further surface transformation and dissolution of surface species.

The morphological changes in the DNPs and SiNPs size during degradation were further investigated by SEM (**Figure 6C**). The SEM images provided direct visual evidence of the progressive morphological changes observed during incubation and complemented the reduction in hydrodynamic diameter measured by DLS. Thus, the SEM observations provided complementary morphological evidence for the enhanced degradation of the SiNP replicas in comparison to DNPs as indicated by DLS. The enhanced degradation observed for SiNPs represents a promising feature for biomedical applications, where material persistence and long-term accumulation are important concerns. However, improved degradability alone does not ensure biological compatibility, particularly because magnesiothermic conversion substantially modifies the chemical composition and surface properties of the starting DNPs. Therefore, we next investigated the cytocompatibility of the converted SiNPs in comparison with their biosilica precursors.

### Preliminary Cytocompatibility Assessment of DNPs and SiNPs

To assess the suitability of the SiNPs for potential biomedical applications, we investigated their effects on cell viability and proliferation in two human colorectal cell models: non-tumorigenic CCD 841 CoN cells and colorectal carcinoma SW620 cells. Both cell lines were exposed to increasing concentrations (1–100 µg/mL) of DNPs and SiNPs for up to 72 h. Cell growth dynamics were monitored in real time using the Incucyte system, with measurements recorded at 6 h intervals to investigate potential concentration- and time-dependent effects. As shown in **Figure 7**, both cell lines exhibited a progressive increase in cell growth over time, with values reaching approximately twice the initial levels by 72 h under most experimental conditions. In CCD 841 CoN cells, the growth profiles following DNPs and SiNPs exposure generally followed a trend comparable to that of untreated controls, although some fluctuations were observed among concentrations and time points, remaining within the experimental standard deviation. Similarly, SW620 cells maintained an overall increasing growth trend following nanoparticle exposure, with some concentration-dependent differences becoming slightly apparent at later time points, particularly at the highest concentrations.

**FIGURE 7.**
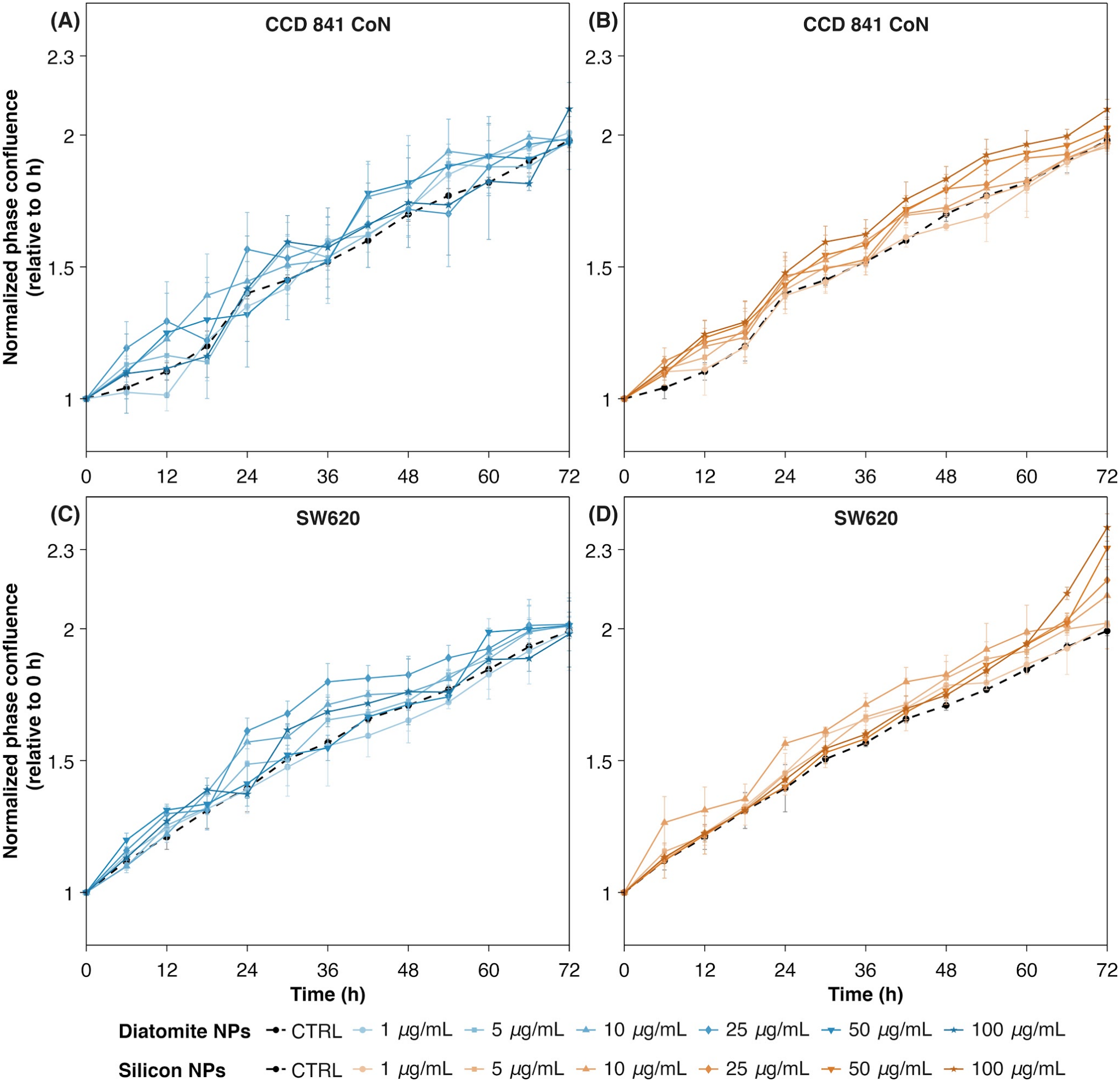
Effects of DNPs and SiNPs on cell growth in CCD 841 CoN and SW620 cells over 72 h. CCD 841 CoN cells treated with DNPs **(A)** and SiNPs **(B)**. SW620 cells treated with DNPs **(C)** and SiNPs **(D)**. Cells were exposed to increasing nanoparticle concentrations (1, 5, 10, 25, 50, and 100 µg/mL), and phase confluence was monitored every 6 h over 72 h. Untreated cells served as controls. Phase confluence was normalized to the value at 0 h (set to 1). Data are presented as mean ± standard deviation.

Overall, the growth curves indicate that neither DNPs nor SiNPs caused a marked reduction in cell viability over the 72 h exposure period at the concentrations tested. The results obtained for DNPs are consistent with previous studies reporting their favorable cytocompatibility profile (Managò et al., 2021). Importantly, SiNPs exhibited a similarly favorable response in both cell models, suggesting that the chemical and structural modifications induced by magnesiothermic conversion did not substantially compromise the cytocompatibility of the starting material. The preservation of growth kinetics in non-tumorigenic colon mucosal cells (CCD 841 CoN) further suggests that neither nanoparticle formulation induces major alterations in cellular proliferation under the investigated conditions. This favorable response is consistent with the absence of substantial cytotoxic effects.

Together with their enhanced degradation behavior, these findings support the potential of diatomite-derived SiNPs as promising platforms for future biomedical applications, including bioimaging and drug delivery.

## CONCLUSION

This study demonstrates a simplified approach for producing porous SiNPs from diatomite, an abundant and low-cost source of naturally structured biosilica. By adapting magnesiothermic reduction to nanosized diatomite using rapid thermal annealing at 650 °C for 2 h, we achieved the conversion of silica into silicon while largely preserving the characteristic porous morphology of the starting nanoparticles. Compared with previously reported procedures, the use of a quartz boat under continuous nitrogen flow eliminates the need for sealed stainless-steel ampoules and heat scavengers, simplifying the experimental configuration and offering potential advantages for future process scale-up.

Importantly, the conversion introduced new physicochemical and optical properties while retaining the diatom-derived nanostructure. Raman spectroscopy confirmed the formation of nanostructured silicon, while PL measurements revealed a broad red emission centered at approximately 730 nm, highlighting the potential of these nanoparticles for optical imaging applications. Furthermore, SiNPs exhibited substantially enhanced degradation under simulated physiological conditions compared with their diatomite precursors, an attractive feature for biomedical applications where material persistence is a concern. Preliminary cytocompatibility studies in non-tumorigenic human colon mucosal cells (CCD 841 CoN) and colorectal carcinoma cells (SW620) showed that both DNPs and SiNPs were generally well tolerated at concentrations up to 100 µg/mL over 72 h, without inhibition of cell growth. Notably, the favorable cellular response observed for SiNPs suggests that magnesiothermic conversion does not substantially compromise the cytocompatibility of the starting biosilica material under the investigated conditions.

Overall, the combination of preserved hierarchical porosity, intrinsic photoluminescence, enhanced degradability, and favorable preliminary cytocompatibility highlights the potential of diatomite-derived SiNPs as multifunctional platforms for biomedical applications, particularly bioimaging and drug delivery. Future investigations should address process reproducibility and scale-up, nanoparticle behavior in biological environments, and more comprehensive biological and functional assessments to establish their suitability for in vivo applications.

## GENERATIVE AI STATEMENT

The authors would like to acknowledge that Generative AI was used to generate the visual content for Figure 1. It was also used to refine the academic language and improve the grammar in the manuscript. The content edited using the Generative AI has been checked for factual accuracy and plagiarism.

## ACKNOWLEDGMENTS

The authors thank DEREF S.p.A. for kindly providing the diatomite sample. They acknowledge the Advanced Light Microscopy (ALM) Node of the Euro-BioImaging research infrastructure for access to imaging facilities and technical support. The authors also thank Vitaliano Tufano for his technical assistance with sample preparation.

## DATA AVAILABILITY STATEMENT

The datasets [GENERATED/ANALYZED] for this study can be found in the [NAME OF REPOSITORY] [LINK]. Please see the “Availability of data” section of [Materials and data policies in the Author guidelines](https://www.frontiersin.org/guidelines/policies-and-publication-ethics#materials-and-data-policies) for more details.

